# Computational Discovery and Evaluation of Natural Compounds Targeting Collagen-Modifying Enzymes: A Novel Therapeutic Strategy to Combat Non-Small Cell Lung Cancer

**DOI:** 10.64898/2026.12.01.770422

**Authors:** Srejani Koley, Satirtha Raha, Debanjan Kundu, Mohan Kumar Durairaj

## Abstract

Screening and identification of small-molecule inhibitors to target collagen biosynthetic enzymes is a promising strategy to overcome extracellular matrix (ECM)-mediated chemoresistance/metastasis in non-small cell lung cancer (NSCLC). In this study, we employed computational approaches to identify potential inhibitors of collagen biosynthetic enzymes, P4HA1 and PLOD2/LH2. We modelled and validated protein structures of selected collagen-modifying enzymes, then used virtual screening, molecular docking, and molecular dynamics simulations to identify natural compounds that bind stably to the catalytic sites of P4HA1 and PLOD2. Among the screened compounds, apigenin demonstrated favourable binding affinity against both PLOD2 and P4AH1, indicating its potential as a collagen biosynthesis inhibitor. We then validated these findings *in vitro* using NSCLC cell lines and L132 normal lung epithelial cells. Pharmacological inhibition of collagen biosynthesis with the known PLOD2 inhibitor minoxidil and the prolyl hydroxylase nonspecific inhibitor DMOG resulted in a dose-dependent reduction in NSCLC cell viability, indicating that disrupting collagen hydroxylation pathways compromises cancer cell survival. Apigenin potently suppressed A549 cell viability and proliferation (IC₅₀ = 202.68 µM) and showed greater inhibitory activity than minoxidil, which required approximately 5–15-fold higher concentrations to inhibit NSCLC cell viability. Importantly, apigenin showed comparatively limited cytotoxicity toward normal lung epithelial L132 cells (IC₅₀ >400 µM), whereas minoxidil reduced L132 viability at higher concentrations (IC₅₀ ≈ 0.7 mM), suggesting a comparatively favourable differential response of apigenin toward NSCLC cells. Furthermore, preliminary *in vitro* hydroxyproline assay findings showed decreased hydroxyproline levels in total protein after apigenin treatment in NSCLC cells, indicating potential suppression of collagen hydroxylation, possibly through inhibition of P4H family enzymes. Collectively, these findings suggest that targeting collagen biosynthetic pathways using pharmacological inhibitors and natural compounds such as apigenin represents a promising therapeutic strategy for NSCLC. Furthermore, efficacy of apigenin in cell based studies highlights the potential of naturally derived compounds with favourable safety profiles as candidates for further preclinical evaluation and eventual clinical translation.

## 1. Introduction

Non-small cell lung cancer (NSCLC) is the most prevalent form of lung cancer and remains one of the most challenging malignancies to treat, due to its aggressive nature, high metastatic potential, disease recurrence, and ability to acquire chemoresistance (**1, 2**). Even with the advances in various treatment modalities, including surgery, radiation therapy, chemotherapy, targeted therapy, and immunotherapy, NSCLC is still characterized by poor patient outcomes (**2**, **3**). Most significant challenges posed by NSCLC are chemoresistance and metastasis due to enhanced self-renewal of cancer stem cells (CSCs) (**4, 5**). Recent studies have indicated that chemoresistance is not only autonomous property of cancer cells but largely a consequence of tumor microenvironment conditions (TME) like hypoxia and extracellular matrix (ECM) remodelling (**6, 7**).

The dysregulated extracellular matrix (ECM) in the tumour microenvironment (TME), particularly increased collagen deposition, aberrant modification, and excessive fibril cross-linking, contributes significantly to tumour progression by promoting ECM stiffness (**8, 9**). A stiffened ECM facilitates cancer cell proliferation, migration, invasion, metastasis, epithelial–mesenchymal transition (EMT), cancer stemness, and therapeutic resistance (**10**). Collagen biosynthesis and maturation involve several post-translational modifications, including proline and lysine hydroxylation and collagen cross-linking, mediated by prolyl 4-hydroxylases (P4Hs), procollagen-lysine 2-oxoglutarate 5-dioxygenases (PLODs/lysyl hydroxylases), and lysyl oxidases/lysyl oxidase-like enzymes (LOX/LOXL). Among these, P4Hs regulate collagen folding, stabilization, and fibril formation, while also influencing hypoxia-inducible factor (HIF)-mediated metabolic adaptation and tumour progression (**12**). PLOD2, particularly under hypoxic conditions through HIF-1α signalling, promotes collagen cross-linking and ECM stiffening, thereby enhancing tumour invasion, EMT, cancer stem cell properties, metastasis, and chemoresistance. Its elevated expression in several cancers, including non-small cell lung cancer (NSCLC), is associated with poor clinical outcomes (**11, 13**). Similarly, LOXL2 facilitates collagen cross-linking through oxidative deamination of lysine and hydroxylysine residues, contributing to ECM stiffness, tumour–stroma interactions, angiogenesis, EMT, and metastatic progression (**14**). Collectively, these findings highlight P4Hs, PLOD2, and LOXL2 as potential therapeutic targets for modulating aberrant collagen remodelling and overcoming tumour-associated drug resistance. Although pharmacological agents such as minoxidil (PLOD2 expression modulator) and dimethyloxalylglycine (DMOG; a 2-oxoglutarate-dependent prolyl hydroxylase inhibitor) have been investigated, their limited specificity highlights the need to identify more effective inhibitors. In this context, the present study investigates the therapeutic potential of targeting collagen biosynthetic enzymes to mitigate drug resistance and metastasis of NSCLCs through integrated in *silico* and *in vitro* approaches. We hypothesized that targeting PLOD2, P4HA1, and associated collagen-modifying enzymes could attenuate ECM remodelling and stiffness, thereby limiting tumour progression and restoring chemotherapy sensitivity. To investigate this, protein structures of PLOD2 and P4HA1 were modelled and validated, followed by virtual screening, molecular docking, and molecular dynamics simulations to identify potential natural-product inhibitors. The computational screening identified five promising natural compounds for targeting collagen-modifying enzymes. Furthermore, apigenin, a selected natural compound, was evaluated for its effects on NSCLC cell viability, proliferation, and collagen deposition by assessing protein-associated hydroxyproline levels. Collectively, this study highlights the therapeutic potential of natural compounds targeting collagen biosynthetic pathways and provides promising novel avenues for developing ECM-directed therapeutic strategies to overcome chemoresistance and combat NSCLC progression.

## 2 -MATERIALS AND METHODS

### 2.1 -Data Collection

The FASTA sequences of PLOD2 and P4HA1 were retrieved from the UniProt database (**15**) and examined for missing residues. Following sequence verification, the respective protein structures were predicted using AlphaFold 3 (**16**).

### 2.2 -Protein Modelling and Validation

We submitted the retrieved FASTA sequence to the AlphaFold server and set the seed value to 1, without adding any other entities. The server generated five models for the submitted sequences. We converted each of the five models from CIF to PDB format. Each model was assessed using the pTM and ipTM scores. The PDB format of the models was then subsequently submitted to the MolProbity server (**17**) for structural analyses. The models with the lowest clash score, the highest regions in Ramachandran-favoured portions, and better MolProbity scores were then selected and further submitted to the ProSA server to evaluate their global Z-score (**18**). The model with the lowest Z-score was then selected and submitted to Galaxy Refine on the Galaxy TBM server (**19**) for overall structural refinement. We further assessed the generated models using MolProbity and PROSA for structural validation. The best models were selection followed the above mentioned parameters. The final chosen models were then submitted to PROCHECK (**20**) through the SAVES 6.1 server (**20**) for Ramachandran Plot analyses.

### 2.3 -Ligand Database Screening

The IMPPAT database (**21**), comprising 123 bioactive compounds from Indian medicinal plants with potential anticancer properties, was used for ligand selection. All compounds were screened using the ProTox-II server (**22**) to evaluate toxicity profiles, Phase I enzyme metabolism, and compliance with Lipinski’s rule of five. Compounds without predicted organ toxicity, carcinogenicity, or mutagenicity and satisfying all Lipinski criteria were shortlisted (**23**). The top five compounds were selected for subsequent molecular docking and molecular dynamics simulations.

### 2.4 -Protein and Ligand Preparation for Molecular Docking

The selected protein models were energy-minimised using SWISS-PDB Viewer (**24**) and converted to PDBQT format using AutoDock 4.2.6. Grid boxes were defined based on previously reported active-site/binding residues, with appropriate X, Y, and Z coordinates and grid dimensions. Ligand structures were energy-minimised using UCSF Chimera 1.10 (**25**) through the steepest-descent algorithm (100 iterations; step size: 0.02 Å). The minimised ligands were saved in MOL2 format and subsequently converted to PDBQT format using AutoDock 4.2.6.

### 2.5 -Molecular Docking using MolModa and AutoDock 4.2.6

Preliminary molecular docking was performed using MolModa (**26**) with energy-minimised protein and ligand structures. The docking parameters included 100 modes and an energy-difference cutoff of 3 kcal/mol, using grid centres and box dimensions defined from previously generated AutoDock parameter files. Further docking analysis was performed using AutoDock 4.2.6 with the Lamarckian Genetic Algorithm (LGA), employing 100 runs, a population size of 150, and 2.5 million energy evaluations, while maintaining default settings for the remaining parameters. The docking procedure was independently performed for each target protein.

### 2.6 -Protein-Ligand Interaction Visualisation

We saved the best conformation for each ligand-protein complex in PDB format. The interactions between the protein and the ligand were analysed using the Protein-Ligand Interaction Profiler (PLIP) (**27**) and BIOVIA Discovery Studio Visualizer.

### 2.7 -Molecular Dynamics and Simulation

Molecular dynamics (MD) simulations were performed using GROMACS 2025.4 through Scientiflow (Scientific Workflow Automation Tool). Initially, apo-protein simulations were conducted for all target proteins over 100 ns using the CHARMM36 force field. The systems were solvated in a dodecahedral box using the TIP3P water model. Energy minimisation was performed using the steepest-descent algorithm for up to 50,000 steps, with a step size of 0.01 and an energy convergence criterion of 1000 kJ/mol. Subsequently, NVT and NPT equilibration were performed using the leapfrog integrator, with 50,000 steps and a 2 fs time step for each equilibration phase. Temperature regulation during NVT equilibration was achieved using the Berendsen thermostat and velocity-rescaling algorithm. Following 100 ps equilibration, each system underwent a 100 ns production run. Long-range electrostatic interactions were treated using the particle-mesh Ewald (PME) method, with a 1.2 nm cutoff and 0.16 nm Fourier grid spacing. All bond lengths were constrained using the LINCS algorithm.

### 2.8 -Molecular Dynamics and Simulation Analyses

We performed various analyses of our apoprotein and simulated protein-ligand complexes to better comprehend our observations. We performed 7 different types of analyses and used the g_rms tool to compute the RMSD of the apoprotein and the protein-ligand complex. We also performed RMSF analyses to characterise residual fluctuations, the gyrate tool to estimate the radius of gyration, and the SASA tool to evaluate overall changes in solvent-accessible surface area (SASA). The g_hbond was analysed to calculate the average number of hydrogen bonds between the protein and ligand over the simulation period. We also estimated the Ligand RMSD separately to understand the ligand’s behaviour and stability throughout the simulation. Further, we performed FEL analyses to assess the overall stability of the protein-ligand complex and to estimate the pathway to the energy minima. MM/PBSA module was used to estimate protein-ligand binding energy and the overall energy contributions to the complex’s stability. We performed the energy analyses for the last 10 ns of the MD production run to reduce computational time.

### 2.9 -Cell line maintenance and passaging

We procured the human NSCLC cell lines A549 & NCIH23, and the L132 human lung epithelial cell line, from the National Centre for Cell Science, Pune, India. A549 cells were maintained in F12K Ham’s medium supplemented with 10% FBS. NCI-H23 cells were grown in RPMI High glucose supplemented with 10% FBS. L132 cells are grown in DMEM with 10% FBS. Cell cultures were maintained and passaged under standard cell culture conditions.

### 2.10 -Cell viability assay

The MTT assay was performed to assess the cytotoxic activity of different treatments on human lung cancer cell lines, such as A549 and NCI-H23, in a 96-well plate. Cells were seeded at approximately 5,000 to 10,000 cells per well in 100 µl complete growth medium and incubated at 37°C in 5% CO₂ for 24hr. Cells were treated with fresh medium containing varying concentrations of the test compound. Vehicle control wells contained a specific concentration of a solvent, such as dimethyl sulfoxide (DMSO). 69 hr post treatment, 10 µL of MTT solution (5 mg/mL in PBS) was added to each well, then the microplate was incubated for 3 hours at 37°C. After incubation, the medium was aspirated and 100 µL of DMSO was added to solubilize the formazan crystals. Microplates were mixed for 10–15 minutes, and absorbance was measured at 570 nm with a reference wavelength of 630 nm (**28**).

Viability was calculated as the difference in absorbance between test samples and untreated cells. The per cent cell viability is calculated as: [(OD value of test cells − OD value of blank) / (OD value of control cells − OD value of blank)] × 100%. Data obtained were presented as means ± standard deviations from three independent experiments, and IC₅₀ values for various compounds were determined by constructing dose-response curves.

### 2.11 -Clonogenic assay

This study employed clonogenic assay to assess the long-term proliferation capacity and colony-forming ability of cancer cells, such as A549 cells, after treatment. We seeded 500–1,000 cells/well in 2 mL of growth medium into 6-well plates and incubated them overnight at 37 °C in a humidified incubator with 5% CO₂ to allow cell attachment. The next day, cells were treated with the chosen concentrations of test compounds. After the designated treatment duration, we carefully discarded the media, washed the cells once with PBS, and added fresh growth medium. Next, we incubated the plates for 10-14 days to allow surviving cells to form visible colonies. We fed the cells with fresh medium every 2 days without dislodging the colonies. After incubation, once all colonies were well formed, we aspirated the medium and gently rinsed the wells with PBS. Cells were then fixed with 4% paraformaldehyde or methanol for 15-20 minutes. Staining was performed with 0.5% crystal violet for 15-30 minutes. Unbound dye was subsequently washed away with distilled water (**29**).

### 2.12 -Hydroxyproline Assay

Samples were subjected to alkaline hydrolysis by adding an equal volume of 4 N NaOH, followed by incubation at 100 °C for 3 hours to ensure complete hydrolysis. The hydrolysed samples were subsequently cooled and neutralized to pH 7.0 using 2 N HCl. An L-hydroxyproline stock solution (1 mg/mL) was prepared in 10 mL. Standard solutions of L-hydroxyproline at concentrations of 4, 8, 12, 14, and 16 µg/mL were dispensed in duplicate into a 96-well plate. Similarly, 20 µL of each prepared unknown sample was added in duplicate. Chloramine-T reagent was freshly prepared using citrate-acetate buffer (pH ∼6), formulated with citric acid monohydrate, anhydrous sodium acetate, and glacial acetic acid. Chloramine-T was added to the buffer immediately before use. Ehrlich’s reagent was prepared using p-dimethylaminobenzaldehyde, 2-propanol, and 60% perchloric acid. Subsequently, 100 µL of Chloramine-T reagent was added to each well, and the plate was incubated at room temperature in the dark for 20 minutes to facilitate the oxidation of hydroxyproline into a pyrrole derivative. This was followed by the addition of 100 µL of Ehrlich’s reagent and incubation at 60 °C for 120 minutes to develop the pink chromophore. Absorbance was measured at 550 nm (**30**).

### 2.13 -Statistical Analysis

We used OriginPro 2026 Student version for graphing and statistical analysis.

## 3. RESULTS AND DISCUSSION

### 3.1 -Elevated expression of PLOD2, P4HA1 and LOXL2 in NSCLCs

Gene expression analysis demonstrated significant upregulation of the extracellular matrix (ECM)-associated genes PLOD2, P4HA1, and LOXL2 in both lung adenocarcinoma (LUAD) and lung squamous cell carcinoma (LUSC) tissues compared with normal lung tissues. Box plot analysis revealed consistently higher transcript levels of these genes in tumour samples, indicating enhanced ECM remodelling activity in non-small cell lung cancer (NSCLC). Among the analysed genes, PLOD2 and LOXL2 showed marked overexpression in both LUAD and LUSC, while P4HA1 also exhibited elevated expression trends in tumour tissues. Kaplan–Meier survival analysis revealed a significant association between elevated expression of these ECM-related genes and reduced overall survival in NSCLC patients. Increased PLOD2 expression was strongly associated with poor prognosis, with a hazard ratio (HR) of 1.66 and a highly significant log-rank *P* value (1.4 × 10⁻16). Similarly, high LOXL2 expression correlated with unfavourable survival outcomes (HR = 1.4; log-rank *P* = 2.1 × 10⁻8). Elevated P4HA1 expression also demonstrated a significant negative impact on patient survival (HR = 1.15; log-rank *P* = 0.019). Collectively, these findings suggest that dysregulated ECM remodelling contributes to NSCLC progression and may indicate aggressive disease behavior (**Figure 1**).

**Figure 1.**
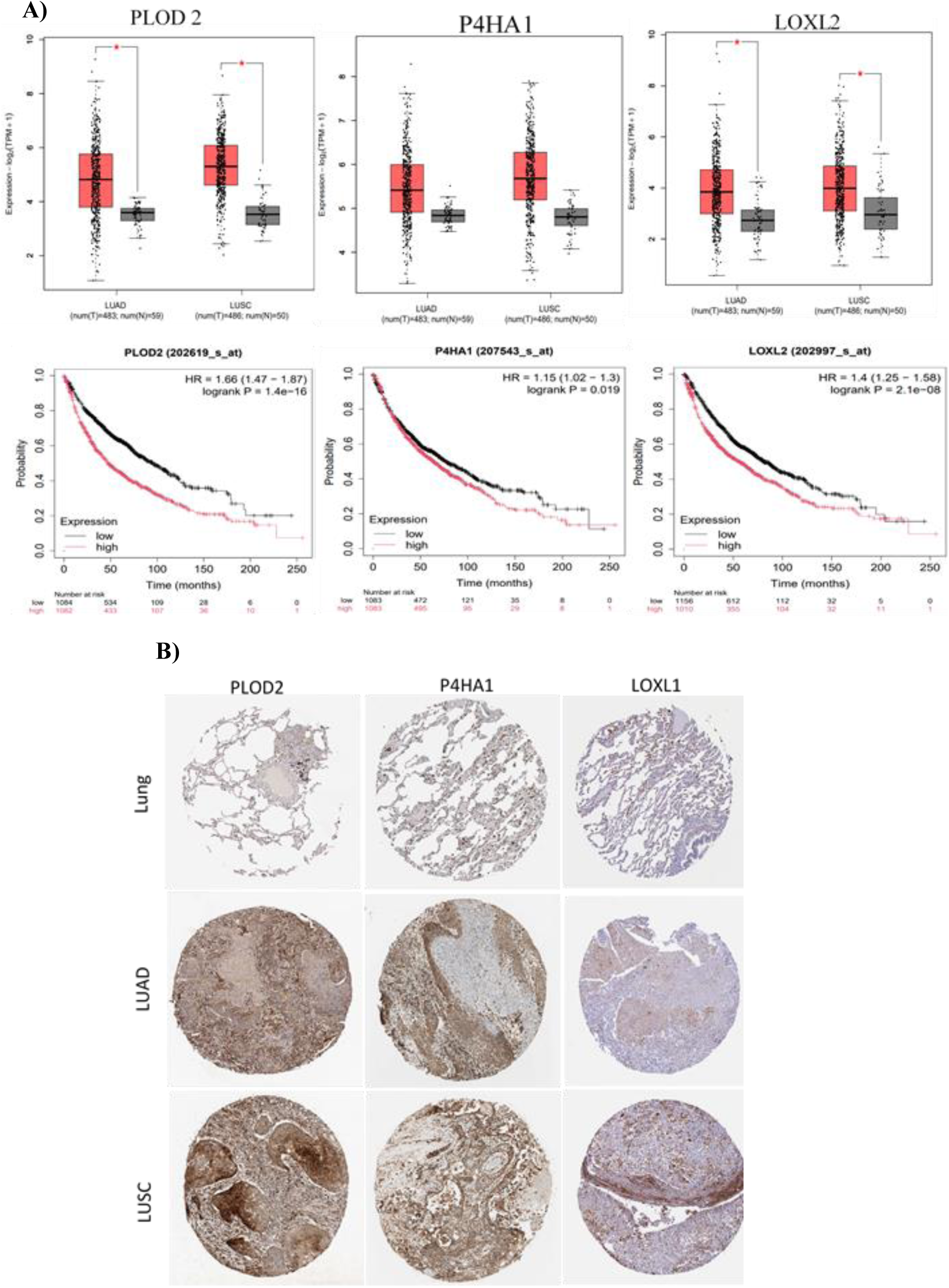
Elevated expression and prognostic significance of collagen biosynthetic enzymes in non-small cell lung cancer (NSCLC). A) Upper Panel: Box plot analysis reveals significantly elevated expression of PLOD2, P4HA1, and LOXL2 in NSCLC tissues compared with normal lung tissues. Tumour samples are represented in red, while normal tissues are shown in grey. Lower panel: Patients with high expression of PLOD2, P4HA1, and LOXL2 had significantly poorer survival outcomes than those with low expression. B) The normal lung tissues exhibit low to moderate staining intensity of PLOD2, P4HA1 and LOXL2, whereas the middle and lower rows represent lung adenocarcinoma and lung squamous cell carcinoma tissues displaying elevated protein expression of indicated collagen biosynthetic enzymes (Images were obtained from the Human Protein Atlas database, https://www.proteinatlas.org/).

### 3.2 -Ligand Database, Toxicity Screening and Pre-processing

Ligand molecules were selected from the COCONUT database (Indian Plant Anticancer Compounds Database). We assessed all selected ligands for toxicity using ProTox 3.0, evaluating organ toxicity, toxicity endpoints, and metabolic properties. Before molecular docking and molecular dynamics simulations, we prepared the ligand structures using UCSF Chimaera. Ligand preparation involved generating optimized three dimensional (3D) geometries, adding hydrogen atoms, assigning partial atomic charges (using Gasteiger charges and the Amber 14ff force field), selecting an appropriate force field, and performing iterative (100 steps) energy minimization using the steepest gradient algorithm until convergence. Open Babel was used to convert file formats and generate the input files required for subsequent docking and simulation studies. Initially, phytochemicals were retrieved from the IMPPAT database and subjected to sequential filtering based on physicochemical and pharmacokinetic parameters. Lipinski’s Rule of Five was applied to eliminate compounds with poor drug-likeness, while ADMET and toxicity prediction analyses were performed to identify molecules possessing acceptable absorption, distribution, metabolism, excretion, and safety profiles. This systematic filtering significantly reduced the number of candidate compounds and ensured that only molecules with desirable pharmacological characteristics were selected for molecular docking. This approach minimizes the likelihood of identifying compounds with excellent binding affinity but poor drug-development potential. The selected ligands are represented in **Figure 2**.

**Figure 2.**
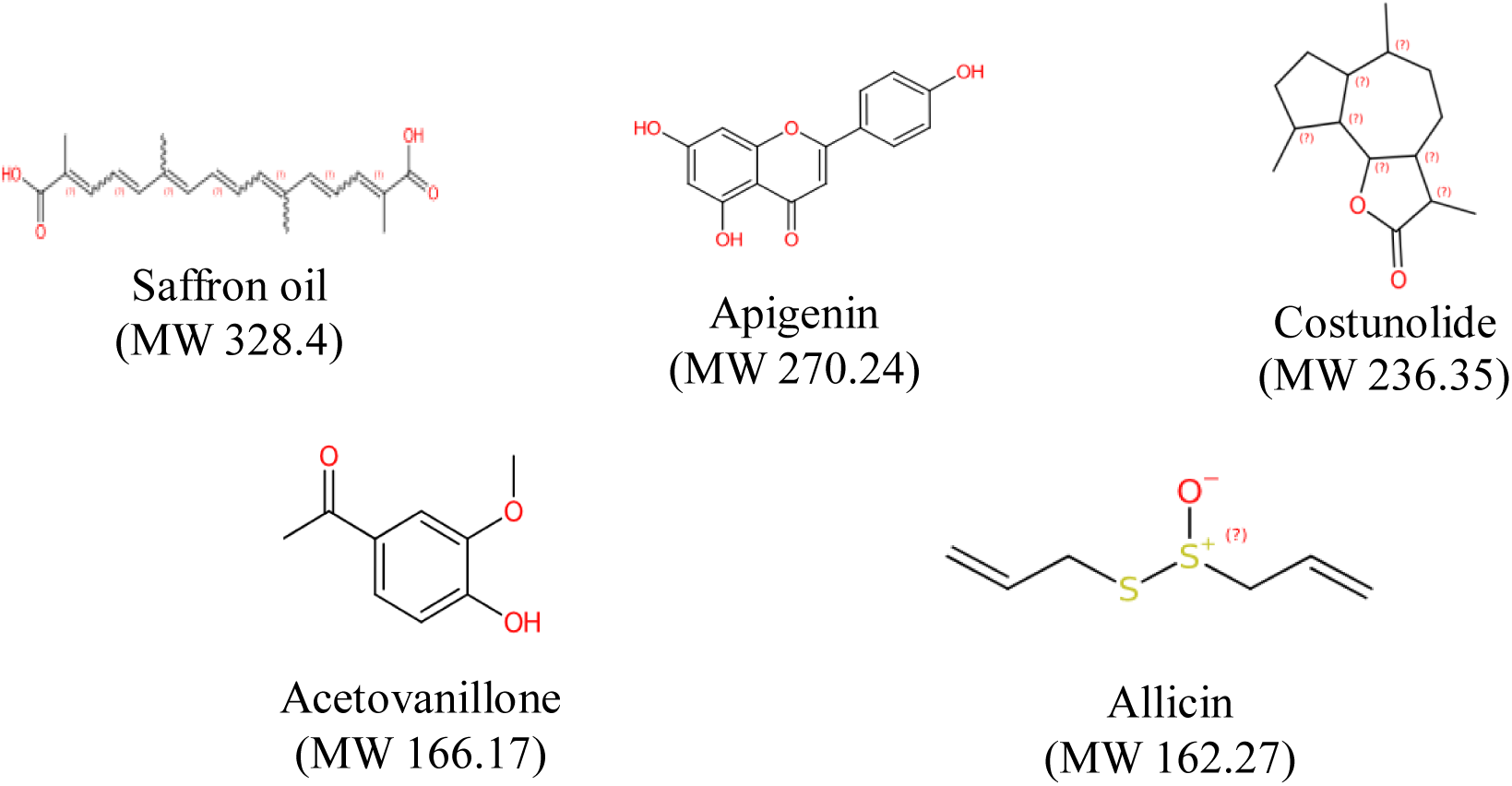
Representative 2D chemical structures of selected candidate compounds used for *in silico* screening. Five compounds were selected based on their reported biological activity and potential therapeutic relevance for molecular docking and analysis. All the five molecules follow Lipinski’s Rule of 5.

### 3.3 -Protein Structure Modelling and Validation

3D protein structures are essential for understanding molecular recognition and structure-based drug discovery. As experimentally resolved crystal structures of the selected collagen biosynthetic enzymes were unavailable or incomplete, amino acid sequences of PLOD2, P4HA1, and LOXL2 were retrieved from UniProt, and structural models were obtained using the AlphaFold Protein Structure Database. AlphaFold generated five ranked models for each protein, which were evaluated using MolProbity based on MolProbity score, clash score, Ramachandran plot statistics, rotamer outliers, and Cβ deviations. Models exhibiting the lowest MolProbity and clash scores, highest percentage of residues in favoured Ramachandran regions, and minimum geometric outliers were selected for further analysis and refinement. AlphaFold confidence was assessed using predicted Local Distance Difference Test (pLDDT) scores, wherein values >90 indicate very high confidence, 70–90 confident predictions, 50–70 low confidence, and <50 very low confidence, often associated with intrinsically disordered or flexible regions. Most residues exhibited high pLDDT scores, particularly within the catalytic domains, whereas lower confidence was predominantly restricted to terminal and flexible loop regions, supporting the reliability of the predicted backbone conformations. The consolidated structural validation data are presented in **Table 2** and **Figure 3**. Predicted Aligned Error (PAE) analysis demonstrated low alignment errors across most residue pairs, particularly within the enzymatically active regions, indicating reliable prediction of relative domain orientations. Slightly elevated PAE values in peripheral regions reflected the inherent flexibility of solvent-exposed loops, which may facilitate substrate recognition and conformational adaptation during catalysis. Ramachandran plot analysis using SAVES 6.1 further demonstrated that most residues in all three proteins occupied the most favoured regions, with a very small percentage in additionally allowed regions and negligible residues in disallowed conformations, indicating favourable backbone geometry and minimal stereochemical distortions. MolProbity validation revealed low clash scores and acceptable rotamer statistics, confirming minimal steric conflicts and appropriate side-chain orientations. The final models exhibited MolProbity scores of 1.47 for PLOD2 and 1.58 for P4HA1, reflecting favourable structural quality comparable to experimentally determined protein structures of similar resolution. Additionally, ProSA analysis demonstrated negative Z-scores for PLOD2 and P4HA1 proteins, consistent with the folding characteristics of experimentally resolved native proteins of comparable size. The Z-scores of −12.31 for PLOD2 and −7.34 for P4HA1, both more negative than the reference threshold of −6, further supported their structural reliability and realistic energetic profiles. Collectively, the agreement among pLDDT confidence scores, PAE analysis, Ramachandran statistics, MolProbity assessment, and ProSA validation confirmed the favourable stereochemical quality, backbone geometry, and folding characteristics of the predicted PLOD2 and P4HA1 structures. These complementary validation approaches established a reliable structural framework for virtual screening, molecular docking, and molecular dynamics (MD) simulations. From a biological perspective, accurate representation of the catalytic domains of PLOD2 and P4HA1 is particularly important, as these enzymes regulate collagen hydroxylation and collagen cross-linking, essential processes governing extracellular matrix (ECM) maturation and increased matrix stiffness. Reliable structural representation of these functionally relevant regions facilitates the investigation of potential ligand-binding interactions and enzyme inhibition. Consequently, the validated protein models provide a robust foundation for identifying potential inhibitors of collagen biosynthesis and exploring their therapeutic potential in mitigating ECM-mediated chemoresistance and metastasis in non-small cell lung cancer (NSCLC).

**Figure 3.**
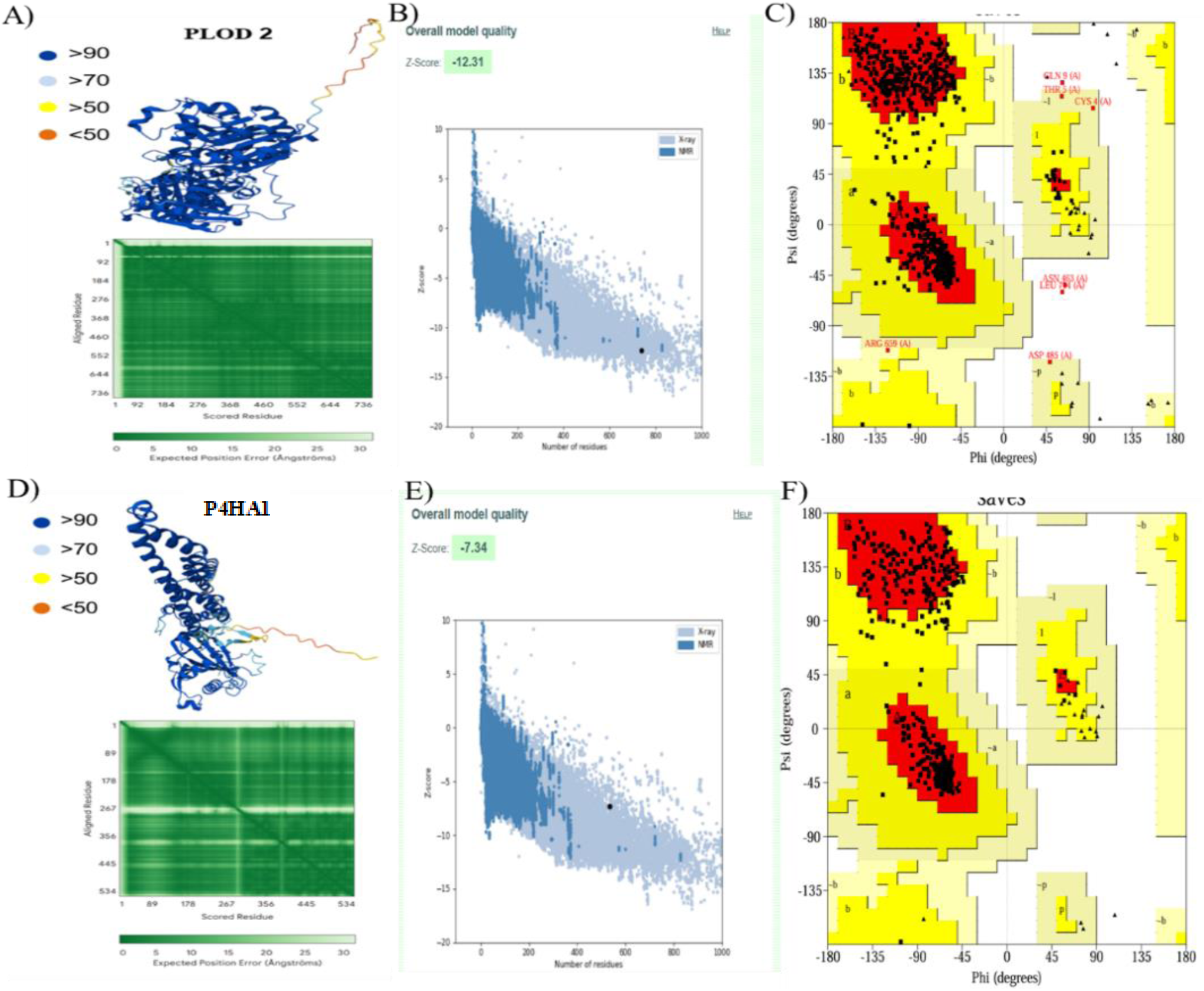
**A, D)** 3D models colored by pLDDT confidence scores with corresponding PAE heatmaps indicating residue-level prediction accuracy. **B, E)** Global quality assessment plots showing ProSA Z-scores (PLOD2: −12.31; P4HA1: −7.34), confirming acceptable model quality. **C, F)** Ramachandran plots demonstrating that most residues of PLOD2 and P4HA1 fall within favourale and allowed regions, indicating good stereochemical reliability.

**Table 1:**
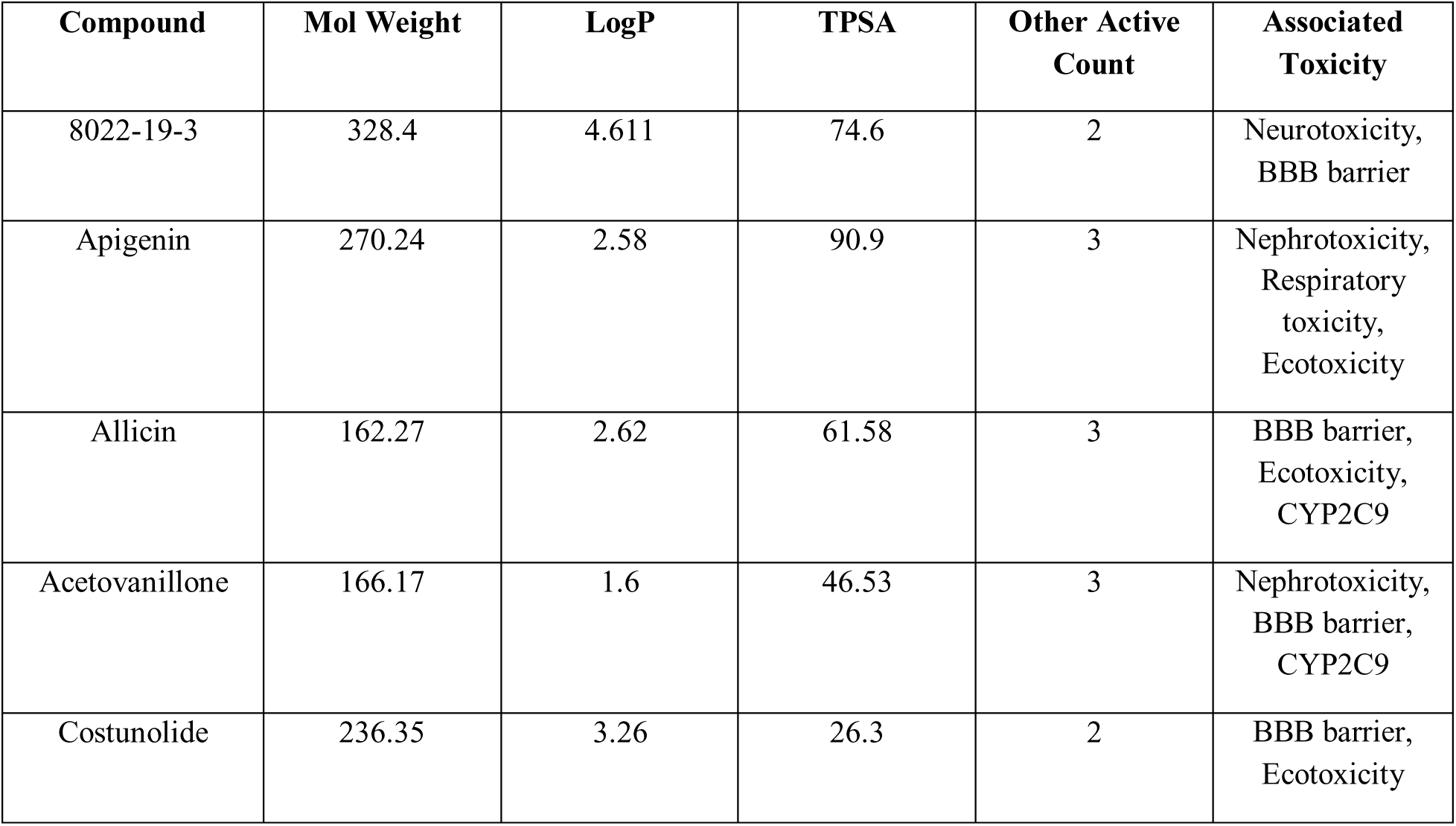
Overview of important physicochemical properties and possible toxicities of the selected compounds. Factors considered are molecular weight (Mol wt), lipophilicity (Log P), polar surface area (PSA), and active counts for biological activity. The toxicity list includes software-predicted endpoints such as BBB permeability, nephrotoxicity, ecotoxicity, respiratory toxicity, and CYP2C9 interaction.

| **Compound** | **Mol Weight** | **LogP** | **TPSA** | **Other Active Count** | **Associated Toxicity** |
|---|---|---|---|---|---|
| 8022-19-3 | 328.4 | 4.611 | 74.6 | 2 | Neurotoxicity, BBB barrier |
| Apigenin | 270.24 | 2.58 | 90.9 | 3 | Nephrotoxicity, Respiratory toxicity, Ecotoxicity |
| Allicin | 162.27 | 2.62 | 61.58 | 3 | BBB barrier, Ecotoxicity, CYP2C9 |
| Acetovanillone | 166.17 | 1.6 | 46.53 | 3 | Nephrotoxicity, BBB barrier, CYP2C9 |
| Costunolide | 236.35 | 3.26 | 26.3 | 2 | BBB barrier, Ecotoxicity |

**Table 2:** Summary of metrics used to assess the quality of the predicted structures of PLOD2 and P4H1. The metrics include confidence score (pLDDT), model-accuracy predictions (pTM and ipTM), favoured Ramachandran percentage, MolProbity score, ProSA Z-score, clash score, and poor rotamers percentage. Both structures have good confidence scores (pLDDT >90) and good stereochemistry (favoured Ramachandran >95%)

| Protein Name | Model no. | pLDDT | ipTM | pTM | RAMA Favour % | Molprobity score | Z Score | Molprobity clash score |
|---|---|---|---|---|---|---|---|---|
| PLOD 2 | 0 | >90 | NA | 0.91 | 95.78 | 1.47 | -12.31 | 3.89 |
| P4HA1 | 0 | >90 | NA | 0.86 | 95.68 | 1.58 | -7.34 | 7.6 |

### 3.4 -The Amino Acid Interactions (INTAA) analysis

We performed the amino acid interactions analysis using the INTAA web server to identify the degree of conservation of the key binding site residues and also their individual contribution to the protein’s overall structural stability for both PLOD2 and P4HA1 (**Table S3**). To our observation, the conserved nature of the binding site residues for PLOD2 is much stronger as compared to the binding site residues of P4HA1. The energy contribution of the amino acid residues of PLOD2 towards the structural integrity of the proteins is also much higher (indicated by more negative energy values) as compared to P4HA1. Hence, PLOD2 is a more appropriate therapeutic target in the collagen biosynthesis pathway. The values in the table, represented as IC, ranged from 0 to 4.32. Values closer to 4.32 represent higher conservation. **Figure 4A, B** shows the residue distribution with respect to conservation and their individual energy contribution.

**Figure 4.**
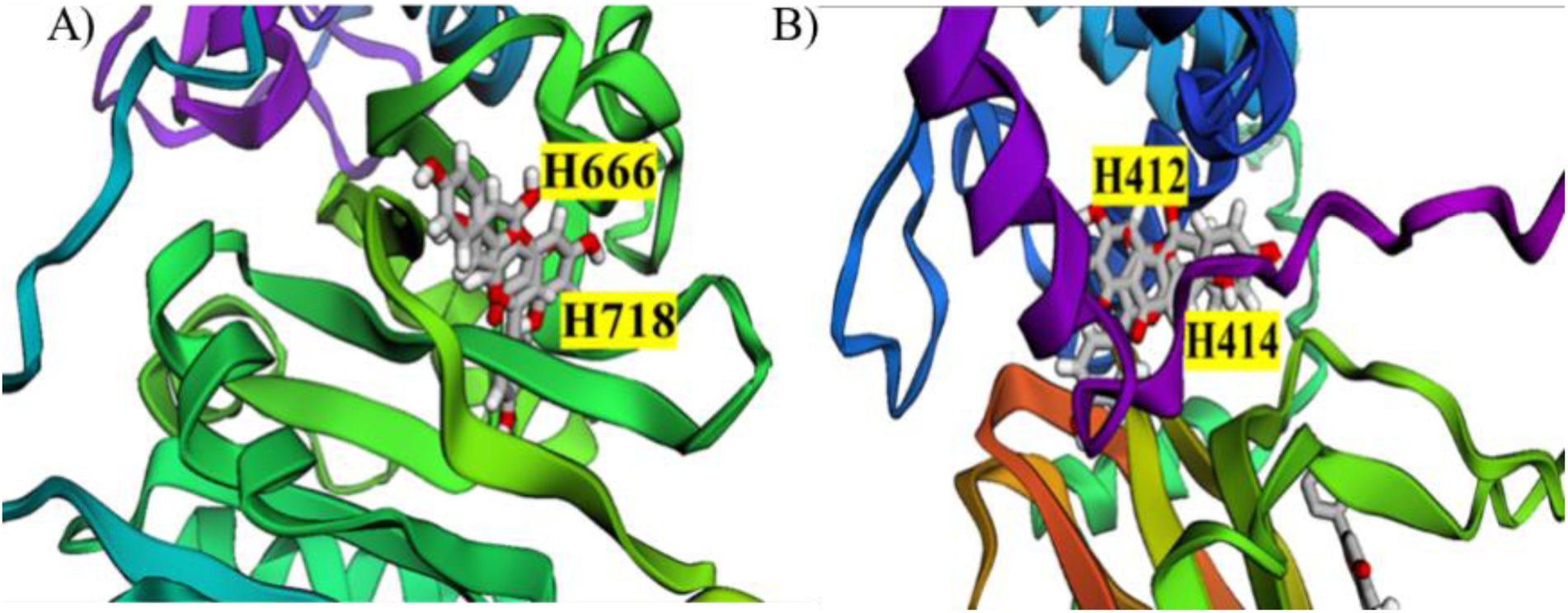
Binding interactions of Apigenin within the active sites of PLOD2 and P4HA1. Molecular docking visualization showing the binding orientation of apigenin within the active sites of PLOD2 (**A**) and P4HA1 (**B**). Key interacting residues are highlighted, including His660 and His718 in PLOD2, and His412 and His414 in P4H1, which are critical for catalytic activity and metal ion coordination. The ligand is shown in stick representation, while the protein backbone is depicted as a ribbon model. These interactions suggest stable ligand binding within the catalytic pocket, supporting its potential inhibitory role

### 3.5 -Molecular docking studies using MolModa and AutoDock 4.2.6

Structure-based virtual screening was employed to identify natural compounds with favourable pharmacological properties and potential inhibitory activity against PLOD2, P4HA1, and LOXL2. Targeting these collagen-modifying enzymes may attenuate ECM remodelling and stiffness, potentially improving drug penetration and therapeutic response in NSCLC. Molecular docking was performed using MolModa to investigate the binding interactions between selected ligands and target proteins. Protein structures obtained from the Protein Data Bank (PDB) or validated predicted models were prepared by removing water molecules, co-crystallized ligands, and non-essential heteroatoms, followed by hydrogen addition and structural optimization. Ligand structures retrieved from public chemical databases were energy-minimized and assigned appropriate protonation states. The binding sites were defined based on experimentally reported active-site residues, co-crystallized ligands, or predicted binding pockets supported by literature evidence. Docking grids were generated to encompass the selected binding regions, with rigid receptor and flexible ligand configurations. Multiple binding poses were generated and ranked according to predicted binding affinity using the default docking parameters (**Table S1**). Both Costunolide and apigenin showed similar binding affinities, warranting further evaluation through molecular dynamics simulations to compare the stability of their respective protein–ligand complexes.

Docking poses were evaluated based on binding energy, ligand orientation, and interactions with key active-site residues, including hydrogen bonds, hydrophobic interactions, π–π stacking, π–cation interactions, and salt bridges. Poses with favorable binding energies, minimal steric clashes, and interactions with functionally important residues were prioritized. Molecular visualization further characterized protein–ligand interactions. Among the screened phytochemicals, apigenin exhibited the most favorable binding affinity towards PLOD2 and P4HA1, indicating its potential as a dual inhibitor of collagen biosynthetic enzymes (**Figure 4A, B; Table S2**). Detailed protein–ligand interaction analysis further showed that apigenin formed multiple stabilizing interactions with residues within or adjacent to the catalytic regions of PLOD2 and P4HA1. These interactions included conventional hydrogen bonds H666 & H718 in PLOD2; H412 and H414 in P4HA1; hydrophobic contacts, van der Waals interactions, π–π stacking, and π–alkyl interactions, all of which contribute collectively to ligand stabilization within the binding pocket. Hydrogen bonds are particularly important because they provide directional specificity and strengthen ligand recognition, whereas hydrophobic interactions reduce the solvent accessibility of the ligand and increase the overall stability of the protein–ligand complex. The presence of multiple complementary interactions therefore suggests that apigenin can form stable complexes with target enzyme, increasing its likelihood of inhibiting enzymatic activity. Orientation of apigenin within the catalytic pockets of the target enzymes suggests a potential inhibitory mechanism through interactions with regions involved in substrate recognition and catalysis. Its occupancy may hinder substrate binding or disrupt essential conformational changes, thereby reducing collagen hydroxylation and cross-linking within the tumor microenvironment.

Docking results revealed that apigenin maintained favourable interaction patterns with PLOD2 and P4HA1, suggesting the structural flexibility of apigenin to fit within distinct catalytic domain. The observed docking behavior is consistent with previous reports showing that apigenin exhibits significant anticancer activity by modulating multiple signaling pathways, including PI3K/Akt, MAPK, NF-κB, and TGF-β signaling (**31**). Ability of apigenin to target both PLOD2 and P4HA1 may offer a multitarget therapeutic advantage by simultaneously inhibiting sequential steps in collagen biosynthesis, limiting compensatory mechanisms, and providing a more effective approach to suppress ECM remodeling. Beyond its established anti-inflammatory and antioxidant properties, apigenin may regulate ECM remodelling and EMT (**35, 36**). Our docking findings further suggest its potential to directly target collagen biosynthetic enzymes, thereby limiting collagen deposition and tumor metastasis (**37**). Overall, molecular docking identified apigenin as the most promising candidate for targeting collagen biosynthesis in NSCLC, based on its favourable binding affinity and consistent interactions with PLOD2 and P4HA1. To further validate these findings and overcome the limitations of static docking predictions, molecular dynamics (MD) simulations were performed to assess complex stability, conformational flexibility, and interaction persistence under physiologically relevant conditions.

### 3.6 -Molecular dynamics and simulation-

Molecular dynamics (MD) simulations were performed to validate the molecular docking results and evaluate the structural stability, conformational flexibility, and persistence of protein–ligand interactions under physiologically relevant conditions (**Figures 5 and 6**). The RMSD profiles of PLOD2–apigenin and P4HA1–apigenin complexes remained relatively stable after initial equilibration, with average values of 0.6-0.7 nm for PLOD2 and 1.1-1.2 nm for P4HA1, indicating minimal structural perturbations. These findings indicate that apigenin binding did not cause significant structural perturbations or destabilize the protein backbone. RMSD and RMSF trajectories for Costunolide with PLOD2 showed greater perturbations, suggesting a different role in protein structural properties. Costunolide in complex with P4AH1 showed lower perturbations than apigenin in RMSD, RMSF, and Radius of gyration. The P4AH1 radius of gyration decreased sharply. This may indicate major structural changes in the protein, suggesting greater compactness in partially folded states. Following minor initial adjustments, both complexes maintained conformational stability and native folding throughout the simulation, suggesting stable accommodation of apigenin within the catalytic pocket. The minimal structural deviations support the stability of the predicted docking poses under dynamic conditions (**Figures 5A and 6A**).

**Figure 5.**
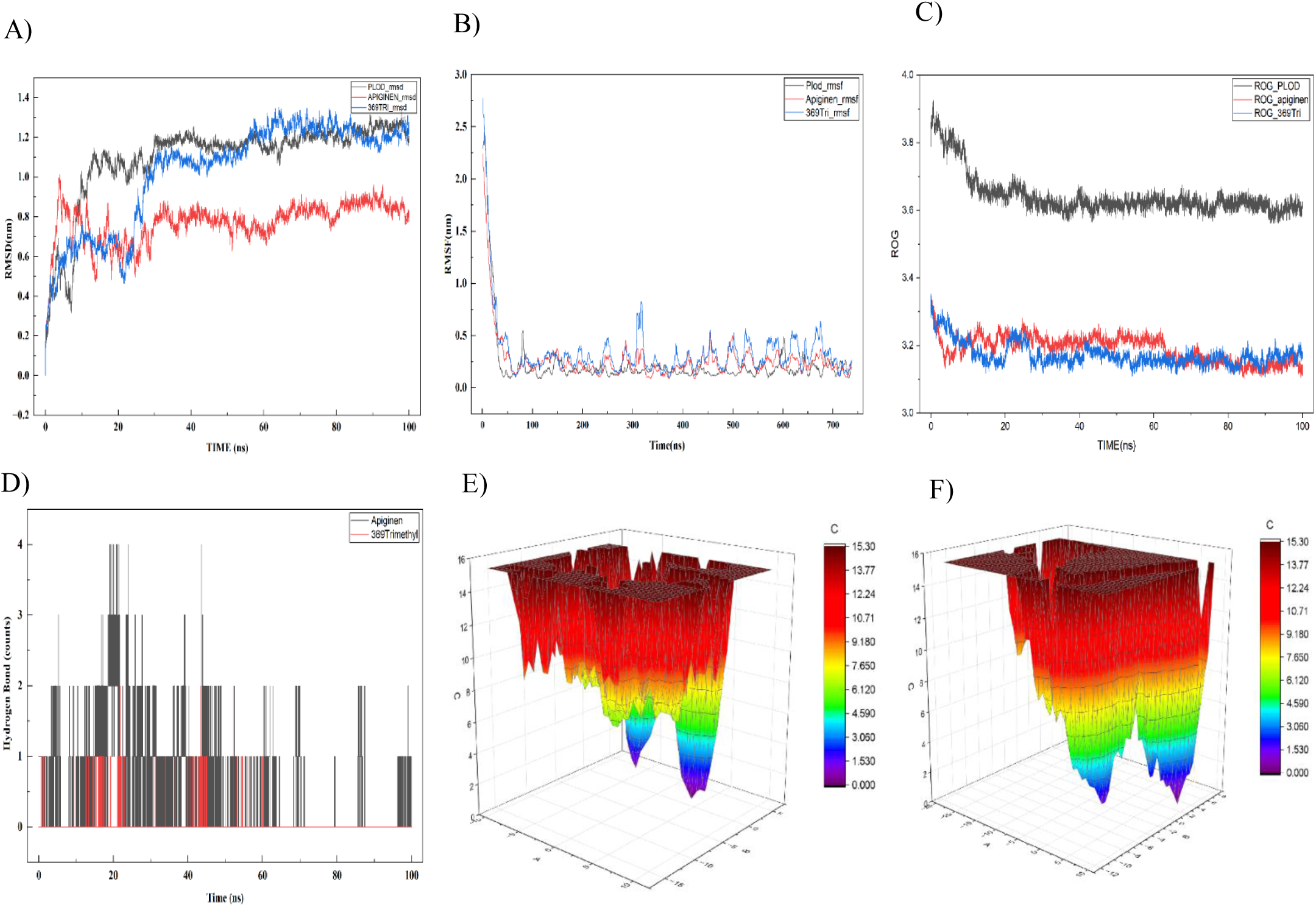
**A-C**) RMSD, RMSF, and ROG of PLOD2 show that the modelled protein is relatively stable over the 100 ns simulation period. **D**) Hydrogen Bond Stability Profile During Molecular Dynamics Simulation. 3D plot of Apigenin (**E**) & Costunolide (3,6,9-trimethyldecahydroazuleno [4,5-b]furan-2(9bh)-one) (**F**).

**Figure 6.**
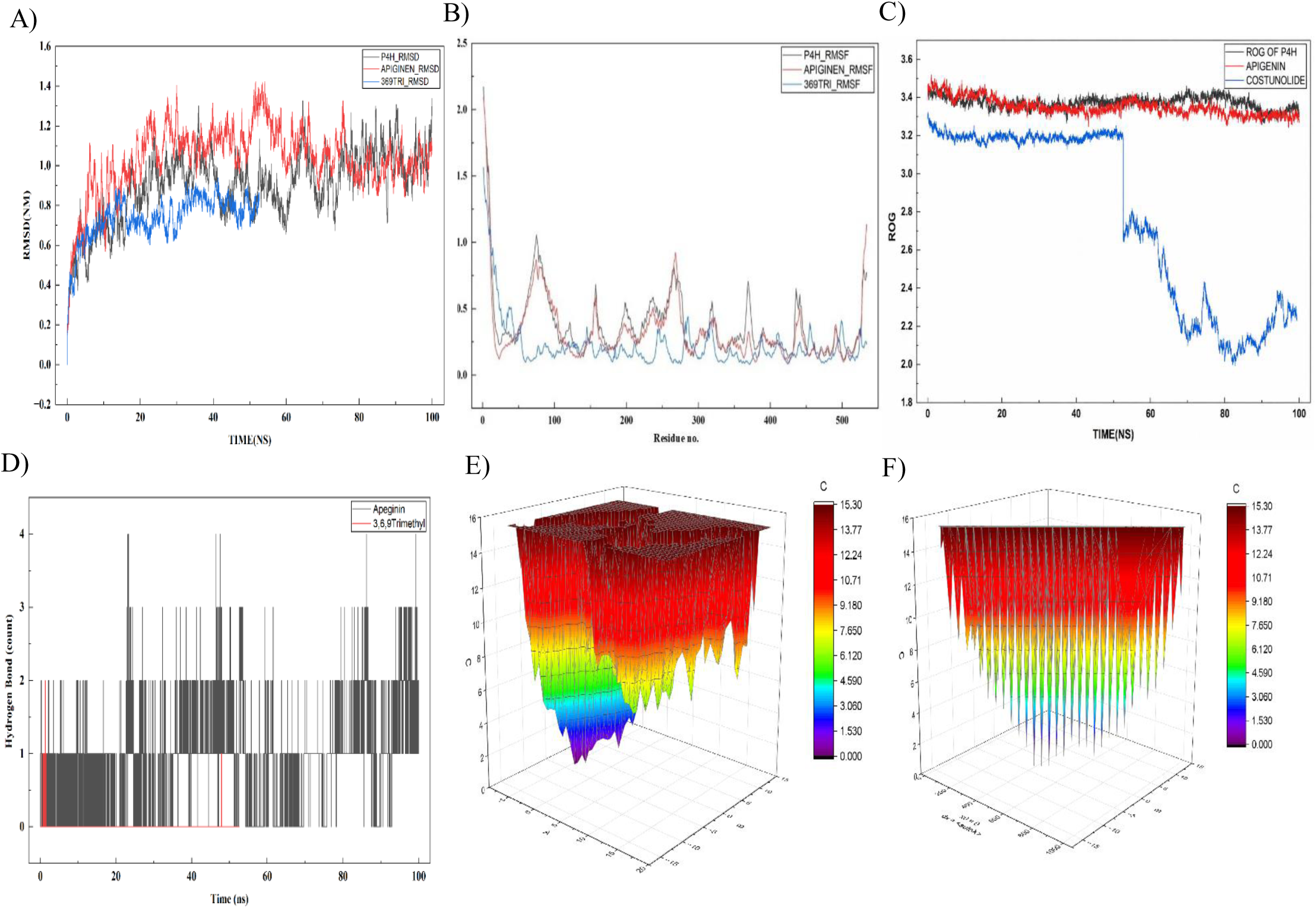
**A-C)** RMSD, RMSF, ROG of P4HA1 show the modelled protein is relatively stable over the 100 ns simulation period **D)** Hydrogen Bond Stability Profile During Molecular Dynamics Simulation. 3D plot of Apigenin (**E**) & Costunolide (3,6,9-trimethyldecahydroazuleno [4,5-b]furan-2(9bh)-one) (**F**)

RMSF analysis revealed relatively low fluctuations across most catalytic residues, while apigenin interactions with key active-site residues (H666, D668, H718, and R728) in PLOD2 suggested potential interference with substrate and co-substrate binding. In P4HA1, interactions involving the catalytic residues H412, D414, H483, and R493 suggested a distinct inhibitory mechanism (**Figure 5B & 6B; Table S4**). Apigenin showed strong interactions with H718 and R728, key residues involved in iron coordination and substrate binding/orientation in PLOD2, potentially interfering with substrate recognition. Increased fluctuations of the catalytic residues H666 and D668 may further disrupt iron coordination and compromise 2-oxoglutarate (2-OG) binding, thereby impairing enzymatic activity. Although higher fluctuations were observed in solvent-exposed loops and terminal regions, these likely reflect intrinsic protein flexibility rather than global structural destabilization. However, perturbations in functionally important regions may restrict substrate accessibility and the conformational changes required for catalysis (**32**). In contrast, apigenin exhibited a distinct interaction pattern with P4HA1, engaging key residues H412, D414, H483, and R493 without markedly perturbing their local environments, potentially restricting co-substrate accessibility and compromising catalytic activity.

Further structural analyses demonstrated that the radius of gyration (Rg) remained relatively constant, indicating preservation of protein compactness upon apigenin binding. Hydrogen-bond analysis revealed average interactions of 0.47 and 0.83 for PLOD2 and P4HA1, respectively, suggesting stronger hydrogen-bond interactions with P4HA1. Although hydrogen-bond numbers fluctuated slightly due to normal thermal motion, the interactions remained stable throughout the simulation. This persistence indicates that apigenin continuously occupied the catalytic pocket without dissociating from the binding site (**Figures 5C-D**; **Figures 6C-D; Table S5**).

Solvent-accessible surface area (SASA) analysis indicated an increase upon apigenin binding to PLOD2 (362.93 to 403.73 nm²), potentially reflecting local conformational changes around the active site. Conversely, apigenin-bound P4HA1 exhibited a decrease in SASA (338.62 to 327.37 nm²), suggesting differential structural responses to ligand binding (**Table S7**). MM/PBSA analysis demonstrated favourable negative binding free energies for both complexes, with van der Waals and electrostatic interactions contributing substantially to ligand binding (**Table S6**). Principal component analysis (PCA) further revealed a relatively compact low-energy conformational basin for PLOD2–apigenin, whereas P4HA1–apigenin exhibited a broader conformational distribution, indicating greater flexibility **(Figure 5E, F; Figure 6E, F)**. Collectively, the consistent findings from RMSD, RMSF, Rg, hydrogen-bond, SASA, MM/PBSA, and PCA analyses support the formation of stable apigenin–protein complexes and its potential as a multitarget inhibitor of collagen biosynthetic enzymes, with comparatively greater structural stability observed for PLOD2.

### 3.7 -Pharmacological inhibition of collagen biosynthetic enzymes reduces NSCLC cell viability

To investigate the effects of targeting collagen biosynthetic pathways on lung cancer cell viability, A549 and NCI-H23 NSCLC cells and normal human epithelial L132 cells were treated with minoxidil, a non-specific LH2/PLOD2 inhibitor. Minoxidil induced a concentration-dependent reduction in cell viability, with IC₅₀ values of 1.03 mM in A549, 3.02 mM in NCI-H23, and 0.7 mM in L132 cells (**Figure 7 A–C**). Both NSCLC cell lines exhibited progressive reductions in viability with increasing drug concentrations, although NCI-H23 cells showed lower sensitivity than A549 cells. The reduction in L132 cell viability indicates that minoxidil was not selective towards malignant cells under the experimental conditions. Considering the role of PLOD2 in collagen lysine hydroxylation, cross-link stabilization, and ECM organization, these findings suggest that perturbation of collagen maturation may compromise cellular viability. However, the differential responses among the cell lines highlight the possibility of cell-specific variations in collagen metabolism, ECM dependence, and drug sensitivity. Similarly, treatment with DMOG, a 2-oxoglutarate analogue that inhibits prolyl hydroxylases, resulted in a concentration-dependent reduction in NSCLC cell viability, with IC₅₀ values of 0.77 mM in A549 and 0.71 mM in NCI-H23 cells (**Figure 7 D, E**). The comparable responses indicate that disruption of prolyl hydroxylase-associated pathways may adversely affect NSCLC cell survival. Since proline hydroxylation is essential for collagen triple-helix stability and maturation, inhibition of these pathways may alter ECM organization and cell–matrix interactions. However, DMOG inhibits multiple 2-oxoglutarate-dependent enzymes, and its cytotoxic effects cannot be attributed exclusively to collagen prolyl 4-hydroxylase inhibition. Furthermore, DMOG treatment reduced prolyl hydroxylation of total cellular proteins in A549 and L132 cells (**Figure 9A**), supporting its inhibitory effect on cellular prolyl hydroxylation processes. Collectively, the findings provide preliminary evidence that pharmacological interference with PLOD2- and prolyl hydroxylase-associated pathways compromises NSCLC cell viability, supporting further investigation of collagen biosynthesis and ECM remodeling as potential therapeutic targets. Further validation using targeted genetic approaches and mechanistic assays is warranted to establish target specificity and therapeutic selectivity.

**Figure 7.**
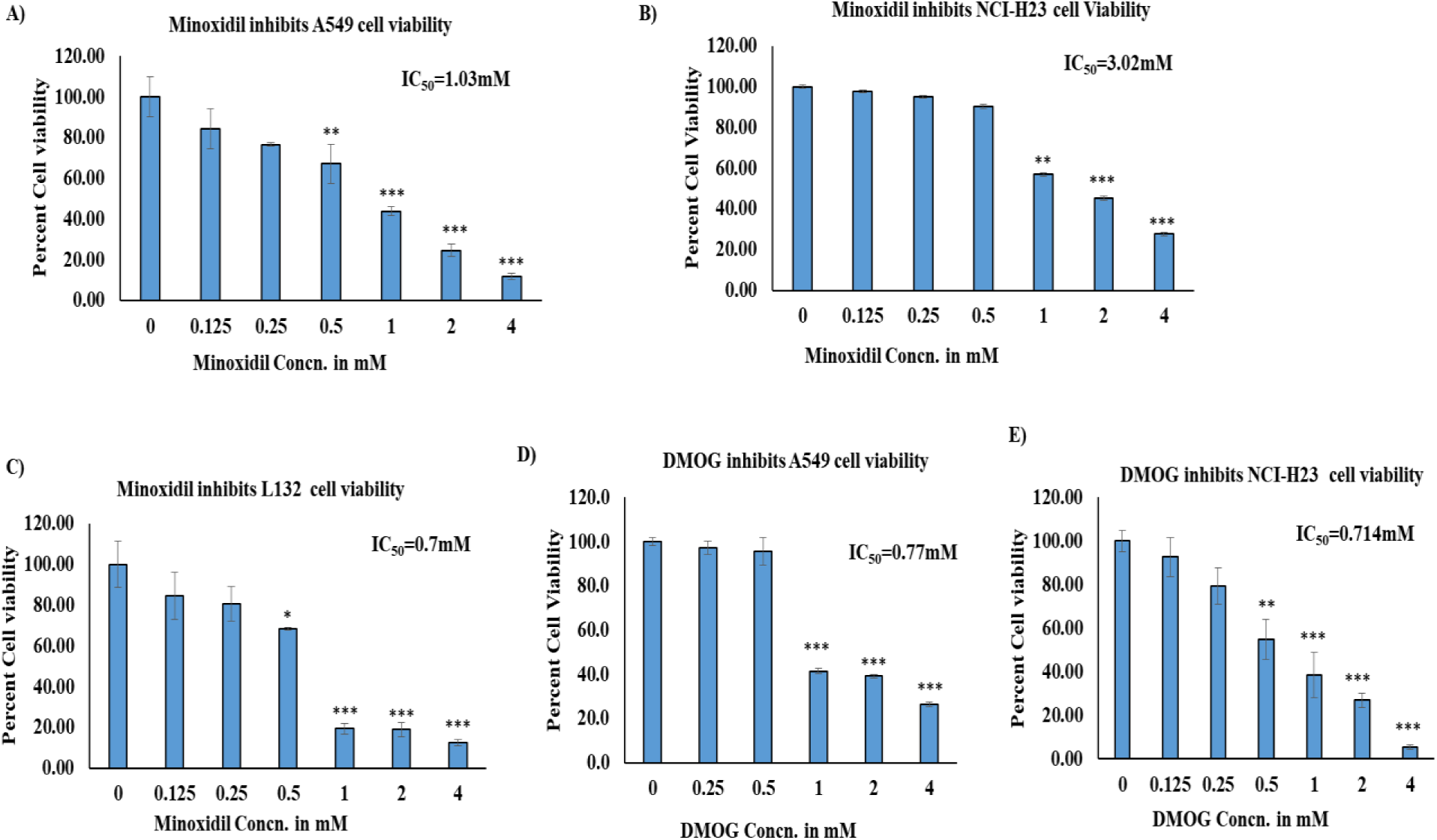
Pharmacological inhibition of collagen biosynthetic enzymes decreases the viability of normal human epithelial cells and NSCLC cells. The lysyl hydroxylase 2 (LH2/PLOD2) inhibitor minoxidil significantly reduced the viability of NSCLC cell lines A549 **(A)** and NCI-H23 **(B)**, as well as normal human epithelial L132 cells **(C)** Dimethylglyoxal (DMOG), a 2-oxoglutarate analogue that inhibits prolyl hydroxylases, significantly decreased the viability of A549 **(D)** and NCI-H23 **(E)** Statistical significance is indicated as * p<0.05 **p<0.01 ***p<0.001

### 3.8 -Apigenin suppresses NSCLC cell viability and proliferation

To investigate the anticancer potential of the natural flavonoid apigenin, we evaluated its effects on NSCLC cell viability and proliferation using A549 cells. We examined the response of normal human epithelial L132 cells in parallel to assess relative effect apigenin on non-malignant cells. Apigenin treatment reduced A549 cell viability in a concentration-dependent manner, whereas the effect on L132 cells was less pronounced across the tested concentration range. These findings suggest that A549 cells are more sensitive to apigenin than normal human epithelial cells under the experimental conditions used. Treatment of A549 cells with increasing concentrations of apigenin resulted in a progressive reduction in cell viability **(Figure 8A)** at a calculated IC_50_ value of 202.68 μM. The concentration-dependent response indicates that apigenin exerts a dose-responsive cytotoxic or anti-proliferative effect on A549 cells. The effect of apigenin on A549 cell proliferation was further supported by cell-density observations shown in the representative microscopy images **(Figure 8C)**. Untreated A549 cells showed relatively high cell density and extensive coverage, consistent with active proliferation and maintenance of a viable adherent cell population. After apigenin exposure, cellular density decreased markedly. Furthermore, preliminary *in vitro* hydroxyproline assay findings revealed decreased hydroxyproline levels in total protein following apigenin treatment in A459 cells (**Figure 9B**) suggesting the potential role of apigenin in inhibiting proline hydroxylase activity.

**Figure 8.**
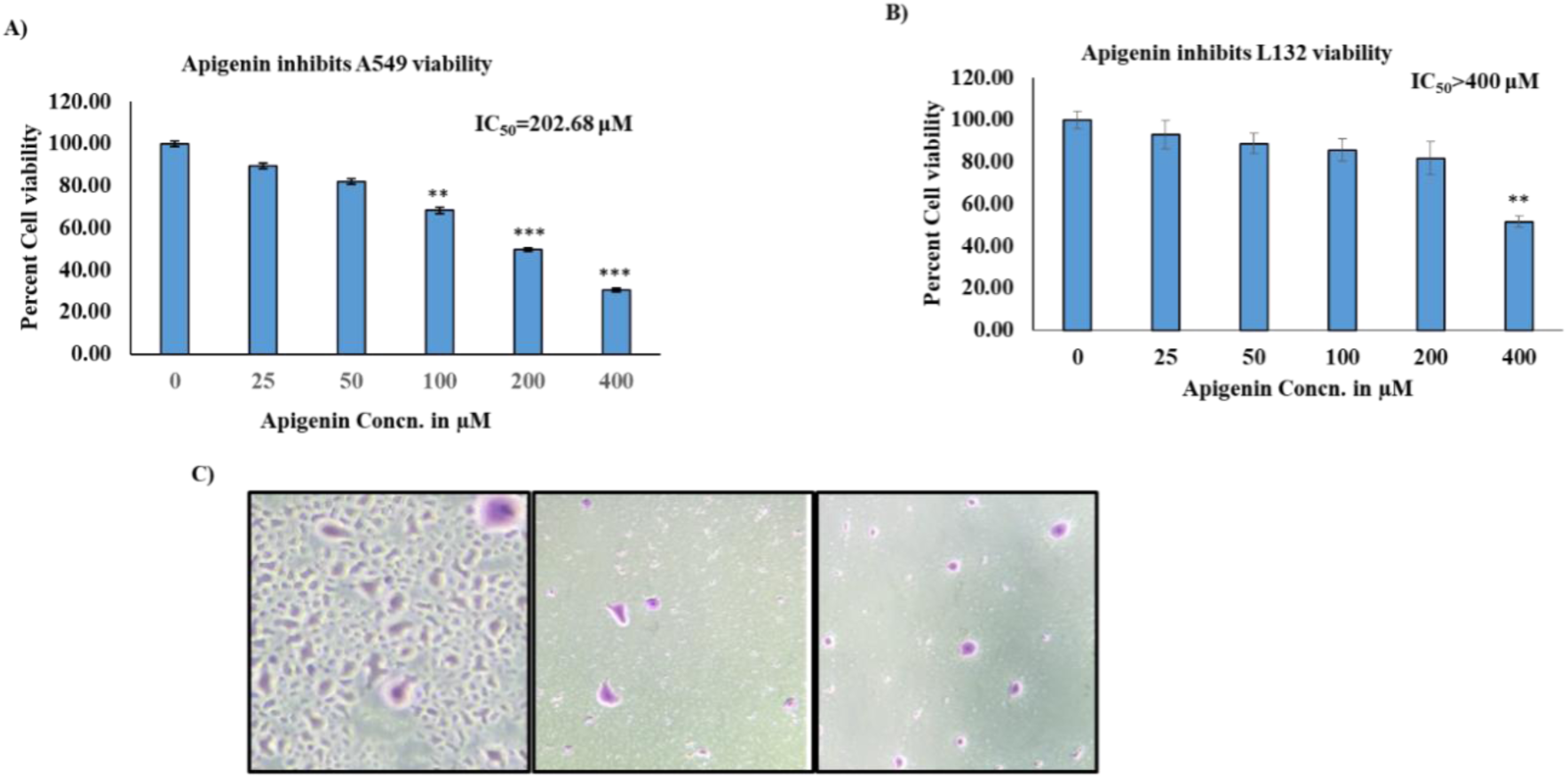
Apigenin reduces cell viability and proliferation in NSCLC cells. Treatment with the natural compound apigenin significantly reduced the viability **(A)** and proliferative capacity **(C)** of A549 cells. In contrast, apigenin exhibited a comparatively low to moderate effect on the viability of normal human epithelial L132 cells **(B)** Statistical significance is indicated as **p<0.01; ***p<0.001

**Figure 9.**
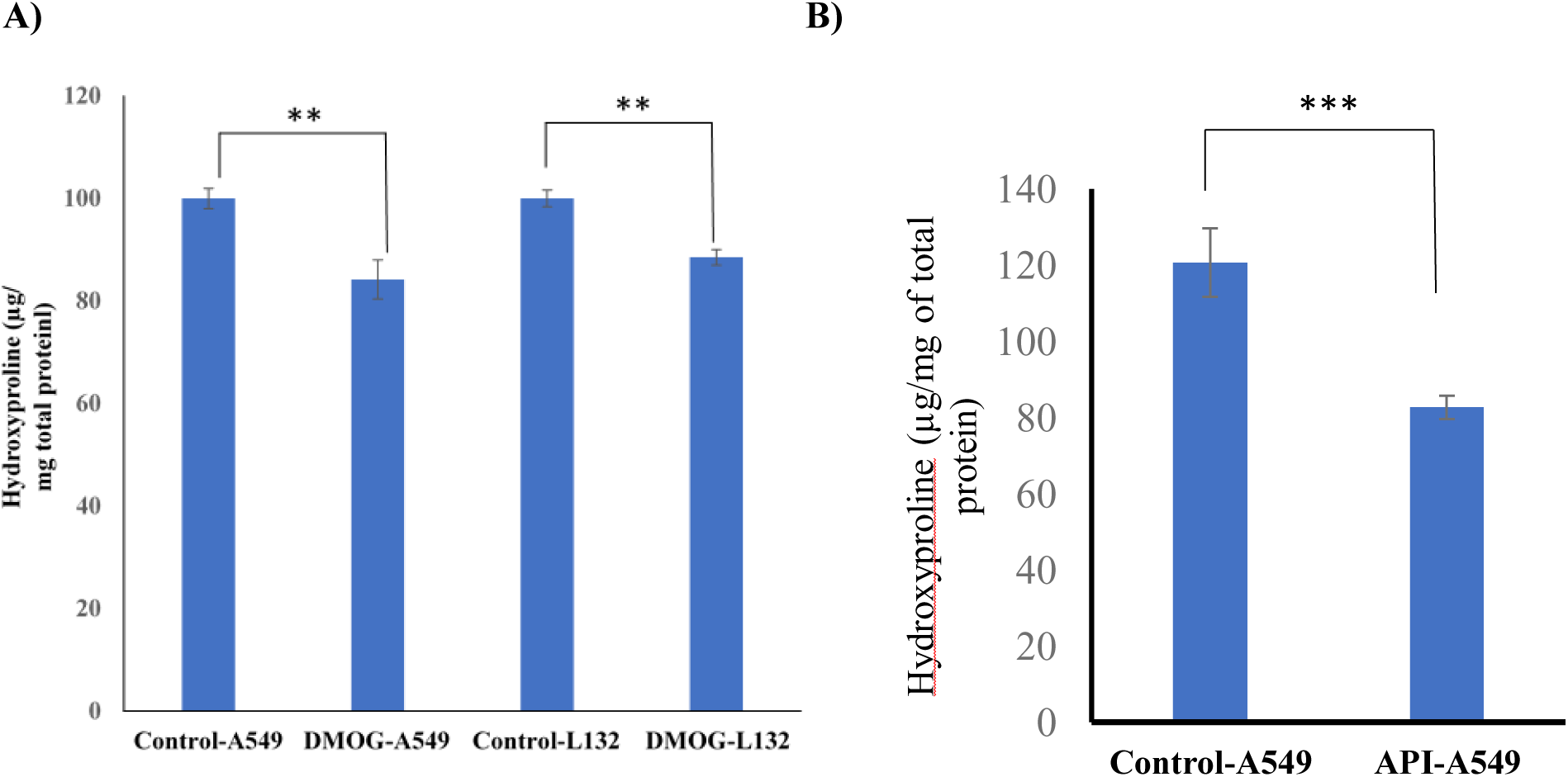
DMOG treatment reduced hydroxyproline levels in total protein from A549 and L132 cells **(A)**. DMOG was treated at 0.7 mM for 72 hr, and total protein was isolated. Total protein was alkali-hydrolysed, and hydroxyproline levels were determined. Apigenin (IC_25_-100µM) treatment for 72 hrs reduced the hydroxyproline levels in A549 cells **(B)**. ** p<0.001, *** p<0.0001

### 3.9 -Differential sensitivity of NSCLC and normal lung epithelial cells to apigenin and minoxidil

Apigenin induced a pronounced concentration-dependent reduction in A549 cell viability (IC₅₀ = 202.68 µM), whereas normal epithelial L132 cells exhibited comparatively lower sensitivity (IC₅₀ = >400 µM). Notably, apigenin demonstrated greater potency against A549 cells than minoxidil, which required approximately 5–15-fold higher concentrations to achieve comparable inhibitory effects in NSCLC cells (**Figure 7A, B**). These findings are consistent with previous reports demonstrating greater sensitivity of NSCLC cells to apigenin-containing flavonoid preparations compared with normal L132 epithelial cells (**38, 39**). Furthermore, unlike minoxidil, which reduced L132 cell viability with an IC₅₀ of approximately 0.7 mM, apigenin exerted relatively limited effects on L132 cells even at concentrations up to 400 µM (**Figure 8B**), suggesting a more favourable differential activity profile. This preferential response may reflect differences in survival signalling, cellular metabolism, and ECM remodelling between malignant and normal epithelial cells. Considering the in silico findings suggesting potential interactions of apigenin with collagen prolyl-4-hydroxylase (C-P4H) and LH2 enzymes, its antiproliferative activity may be associated with altered collagen biosynthesis and ECM organization, potentially affecting matrix-dependent signalling and mechanotransduction. However, this proposed mechanism requires further validation through direct assessment of collagen synthesis, ECM-associated molecular changes, and target-specific inhibition. Overall, these findings demonstrate the concentration-dependent suppression of A549 cell viability by apigenin, accompanied by comparatively lower cytotoxicity towards normal L132 cells.

## 4 -Discussion and Conclusion

The present study integrates computational modelling and experimental validation to identify potential inhibitors of collagen biosynthetic enzymes implicated in NSCLC progression. Bioinformatic analyses revealed significant overexpression of PLOD2, P4HA1, and LOXL2 in NSCLC, with elevated expression associated with poor patient prognosis, supporting their therapeutic relevance. Structure-based virtual screening identified apigenin as a promising phytochemical candidate, exhibiting favorable drug-likeness and binding affinity towards the target enzymes. Molecular dynamics simulations further supported the structural stability of these protein–ligand complexes, suggesting favorable target interactions. Computational modelling and structural validation of PLOD2 and P4HA1 provided reliable protein models for subsequent docking and molecular dynamics analyses.

Apigenin exhibited favorable binding interactions with both enzymes, although their interaction profiles differed. Binding energy decomposition revealed a major contribution of electrostatic interactions to apigenin–PLOD2 binding, whereas P4HA1 exhibited a greater number of hydrogen bonds. Despite fewer hydrogen bonds, apigenin demonstrated stronger overall binding affinity towards PLOD2, supported by favourable van der Waals and solvation energy contributions. In contrast, greater RMSD fluctuations and comparatively weaker binding energetics were observed for the P4HA1 complex, suggesting differences in ligand-binding stability and molecular interactions. Experimental validation further supported the computational findings. MTT and clonogenic assays demonstrated reduced NSCLC cell viability and proliferative capacity following apigenin treatment, while hydroxyproline estimation indicated a reduction in collagen-associated content.

Collectively, these findings suggest that apigenin may modulate collagen biosynthesis through interactions with collagen-modifying enzymes, potentially disrupting ECM remodelling and tumour-supportive microenvironmental properties. NSCLC remains a major therapeutic challenge, particularly due to acquired resistance to conventional chemotherapy, including cisplatin. Increasing evidence implicates tumour microenvironment alterations, particularly aberrant ECM remodeling and collagen deposition, in tumour progression and therapeutic resistance. The present findings highlight the potential of targeting collagen biosynthetic pathways as an alternative strategy to interfere with ECM-mediated tumor progression. Notably, apigenin exhibited greater inhibitory activity at comparatively lower concentrations than the pharmacological inhibitors evaluated, while normal lung epithelial L132 cells demonstrated relatively lower sensitivity. These observations suggest a potentially favorable therapeutic window, warranting further investigation. Nevertheless, comprehensive mechanistic studies addressing collagen synthesis, hydroxylation, ECM organization, apoptosis and cell-cycle regulation, alongside in vivo efficacy and safety assessments, are essential to establish the therapeutic potential of apigenin and related natural compounds as adjuncts to conventional NSCLC treatment.

## Acknowledgement

All authors thank the Department of Biotechnology, School of Bioengineering, SRM Institute of Science and Technology. S.K. is also thankful for the institutional fellowship and the research contingency to carry out the project. The authors also thank the Head of the Department, the Faculty Advisors, and other teaching and non-teaching staff of the department. The corresponding author, M.D.K. and D.K., acknowledges the departmental financial support, research facility support, and support from the Head of the Department and Chair of Bioengineering.

## Declarations

### Conflict of Interest

The authors declare that they have no known competing financial interests or personal relationships that could have appeared to influence the work reported in this paper.

### Funding

The authors declare that no additional funds or grants, or other support, were received during the preparation of this manuscript, other than those mentioned above.

## Declaration of generative AI and AI-assisted technologies in the manuscript preparation process

During the preparation of this work, the author(s) used GRAMMARLY to rectify and minimise grammatical errors and improve the overall flow of the manuscript. After using this tool/service, the author(s) reviewed and edited the content as needed and take(s) full responsibility for the content of the published article.

## Notes

### Competing Interest Statement

The authors have declared no competing interest.

## REFERENCES

1. Siegel RL, Giaquinto AN, Jemal A. Cancer statistics, 2024. CA A Cancer J Clinicians. 2024 Jan;74(1):12–49. doi:10.3322/caac.21820

2. Herbst RS, Morgensztern D, Boshoff C. The biology and management of non-small cell lung cancer. Nature. 2018 Jan;553(7689):446–54. doi:10.1038/nature25183

3. Duma N, Santana-Davila R, Molina JR. Non–Small Cell Lung Cancer: Epidemiology, Screening, Diagnosis, and Treatment. Mayo Clinic Proceedings. 2019 Aug;94(8):1623–40. doi:10.1016/j.mayocp.2019.01.013

4. Galluzzi L, Senovilla L, Vitale I, Michels J, Martins I, Kepp O, et al. Molecular mechanisms of cisplatin resistance. Oncogene. 2012 Apr 12;31(15):1869–83. doi:10.1038/onc.2011.384

5. Brose MS, Bible KC, Chow LQM, Gilbert J, Grande C, Worden F, et al. Management of treatment-related toxicities in advanced medullary thyroid cancer. Cancer Treatment Reviews. 2018 May;66:64–73. doi:10.1016/j.ctrv.2018.04.007

6. Hinshaw DC, Shevde LA. The Tumor Microenvironment Innately Modulates Cancer Progression. Cancer Research. 2019 Sep 15;79(18):4557–66. doi:10.1158/0008-5472.CAN-18-3962

7. Vaupel P, Mayer A. Hypoxia in cancer: significance and impact on clinical outcome. Cancer Metastasis Rev. 2007 Jul 24;26(2):225–39. doi:10.1007/s10555-007-9055-1

8. Lu P, Takai K, Weaver VM, Werb Z. Extracellular Matrix Degradation and Remodeling in Development and Disease. Cold Spring Harbor Perspectives in Biology. 2011 Dec 1;3(12):a005058–a005058. doi:10.1101/cshperspect.a005058

9. Pickup MW, Mouw JK, Weaver VM. The extracellular matrix modulates the hallmarks of cancer. EMBO Reports. 2014 Dec;15(12):1243–53. doi:10.15252/embr.201439246

10. Reeva H, Mahesh G, Manjunath U, Selvamurugan N, MohanKumar D. The Crucial Nexus: Unveiling the Role of Collagen in Cancer Progression. Seminars in Oncology. 2025 Jun;52(3):152346. doi:10.1016/j.seminoncol.2025.152346

11. Cox TR, Erler JT. Remodeling and homeostasis of the extracellular matrix: implications for fibrotic diseases and cancer. Disease Models & Mechanisms. 2011 Mar 1;4(2):165–78. doi:10.1242/dmm.004077

12. Gogineni E, Zhang I, Rana Z, Marrero M, Gill G, Sharma A, et al. Quality of Life Outcomes Following Organ-Sparing SBRT in Previously Irradiated Recurrent Head and Neck Cancer. Front Oncol. 2019 Sep 10;9:836. doi:10.3389/fonc.2019.00836

13. Eisinger-Mathason TSK, Zhang M, Qiu Q, Skuli N, Nakazawa MS, Karakasheva T, et al. Hypoxia-Dependent Modification of Collagen Networks Promotes Sarcoma Metastasis. Cancer Discovery. 2013 Oct 1;3(10):1190–205. doi:10.1158/2159-8290.CD-13-0118

14. Wen B, Xu LY, Li EM. LOXL2 in cancer: regulation, downstream effectors and novel roles. Biochimica et Biophysica Acta (BBA) - Reviews on Cancer. 2020 Dec;1874(2):188435. doi:10.1016/j.bbcan.2020.188435

15. The UniProt Consortium, Bateman A, Martin MJ, Orchard S, Magrane M, Ahmad S, et al. UniProt: the Universal Protein Knowledgebase in 2023. Nucleic Acids Research. 2023 Jan 6;51(D1):D523–31. doi:10.1093/nar/gkac1052

16. Jumper J, Evans R, Pritzel A, Green T, Figurnov M, Ronneberger O, et al. Highly accurate protein structure prediction with AlphaFold. Nature. 2021 Aug 26;596(7873):583–9. doi:10.1038/s41586-021-03819-2

17. Chen VB, Arendall WB, Headd JJ, Keedy DA, Immormino RM, Kapral GJ, et al. *MolProbity*: all-atom structure validation for macromolecular crystallography. Acta Crystallogr D Biol Crystallogr. 2010 Jan 1;66(1):12–21. doi:10.1107/S0907444909042073

18. Wiederstein M, Sippl MJ. ProSA-web: interactive web service for the recognition of errors in three-dimensional structures of proteins. Nucleic Acids Research. 2007 May 8;35(Web Server):W407–10. doi:10.1093/nar/gkm290

19. Heo L, Park H, Seok C. GalaxyRefine: protein structure refinement driven by side-chain repacking. Nucleic Acids Research. 2013 Jul 1;41(W1):W384–8. doi:10.1093/nar/gkt458

20. Laskowski RA, MacArthur MW, Moss DS, Thornton JM. PROCHECK: a program to check the stereochemical quality of protein structures. J Appl Crystallogr. 1993 Apr 1;26(2):283–91. doi:10.1107/S0021889892009944

21. Mohanraj K, Karthikeyan BS, Vivek-Ananth RP, Chand RPB, Aparna SR, Mangalapandi P, et al. IMPPAT: A curated database of Indian Medicinal Plants, Phytochemistry And Therapeutics. Sci Rep. 2018 Mar 12;8(1):4329. doi:10.1038/s41598-018-22631-z

22. Banerjee P, Eckert AO, Schrey AK, Preissner R. ProTox-II: a webserver for the prediction of toxicity of chemicals. Nucleic Acids Research. 2018 Jul 2;46(W1):W257–63. doi:10.1093/nar/gky318

23. Benet LZ, Hosey CM, Ursu O, Oprea TI. BDDCS, the Rule of 5 and drugability. Advanced Drug Delivery Reviews. 2016 Jun;101:89–98. doi:10.1016/j.addr.2016.05.007

24. Guex N, Peitsch MC. SWISS-MODEL and the Swiss-Pdb Viewer: An environment for comparative protein modeling. Electrophoresis. 1997 Jan;18(15):2714–23. doi:10.1002/elps.1150181505

25. Pettersen EF, Goddard TD, Huang CC, Couch GS, Greenblatt DM, Meng EC, et al. UCSF Chimera—A visualization system for exploratory research and analysis. J Comput Chem. 2004 Oct;25(13):1605–12. doi:10.1002/jcc.20084

26. Koes DR, Baumgartner MP, Camacho CJ. Lessons Learned in Empirical Scoring with smina from the CSAR 2011 Benchmarking Exercise. J Chem Inf Model. 2013 Aug 26;53(8):1893– 904. doi:10.1021/ci300604z

27. Morris GM, Huey R, Lindstrom W, Sanner MF, Belew RK, Goodsell DS, et al. AutoDock4 and AutoDockTools4: Automated docking with selective receptor flexibility. J Comput Chem. 2009 Dec;30(16):2785–91. doi:10.1002/jcc.21256

28. Mosmann T. Rapid colorimetric assay for cellular growth and survival: Application to proliferation and cytotoxicity assays. Journal of Immunological Methods. 1983 Dec;65(1–2):55–63. doi:10.1016/0022-1759(83)90303-4

29. Franken NAP, Rodermond HM, Stap J, Haveman J, Van Bree C. Clonogenic assay of cells in vitro. Nat Protoc. 2006 Dec;1(5):2315–9. doi:10.1038/nprot.2006.339

30. Cissell DD, Link JM, Hu JC, Athanasiou KA. A Modified Hydroxyproline Assay Based on Hydrochloric Acid in Ehrlich’s Solution Accurately Measures Tissue Collagen Content. Tissue Engineering Part C: Methods. 2017 Apr;23(4):243–50. doi:10.1089/ten.tec.2017.0018

31. Yan X, Qi M, Li P, Zhan Y, Shao H. Apigenin in cancer therapy: anti-cancer effects and mechanisms of action. Cell Biosci. 2017 Dec;7(1):50. doi:10.1186/s13578-017-0179-x

32. Scietti L, Moroni E, Mattoteia D, Fumagalli M, De Marco M, Negro L, et al. A Fe2+-dependent self-inhibited state influences the druggability of human collagen lysyl hydroxylase (LH/PLOD) enzymes. Front Mol Biosci. 2022 Aug 25;9:876352. doi:10.3389/fmolb.2022.876352

33. Zhang BD, Zhao DR, Liu MT, Yang LQ, Sang P. Carba-NAD binding activates SIR2 by reshaping conformational plasticity and rewiring long-range allosteric networks. Jardón-Valadez E, editor. PLoS Comput Biol. 2026 Feb 20;22(2):e1013966. doi:10.1371/journal.pcbi.1013966

34. Taiyab A, Choudhury A, Haider S, Rathi A, Hussain A, Alajmi MF, et al. Repurposing resveratrol for redox-mediated inhibition of MTH1 in breast cancer. Sci Rep. 2025 Sep 29;15(1):33599. doi:10.1038/s41598-025-18855-5

35. Hu X, Yang Z, Tang R, et al. Apigenin inhibits endothelial-to-mesenchymal transition of coronary artery endothelial cells and myocardial fibrosis by regulating ribosome biogenesis through GTPBP4 modulation. Hum Cell. 2025;38(6):157. Published 2025 Sep 12. doi:10.1007/s13577-025-01291-y

36. Naponelli V, Rocchetti MT, Mangieri D. Apigenin: Molecular Mechanisms and Therapeutic Potential against Cancer Spreading. Int J Mol Sci. 2024;25(10):5569. Published 2024 May 20. doi:10.3390/ijms25105569

37. Oh HM, Cho CK, Lee NH, Son CG. Experimental evidence for anti-metastatic actions of apigenin: a mini review. Front Oncol. 2024;14:1380194. Published 2024 Mar 7. doi:10.3389/fonc.2024.1380194

38. Lan T, He S, Luo X, et al. Disruption of NADPH homeostasis by total flavonoids from Adinandra nitida Merr. ex Li leaves triggers ROS-dependent p53 activation leading to apoptosis in non-small cell lung cancer cells. J Ethnopharmacol. 2024;332:118340. doi:10.1016/j.jep.2024.118340

39. Sarı ZB, Sarı ME, Aytar EC, et al. Flow Cytometry and Gene Expression Modulation by Euphorbia rigida Methanol Extract in A549 Lung Cancer Cells: Induction of Apoptosis Through Bax, Caspase-9, and Bcl-2 Pathways. Adv Biol (Weinh). 2025;9(9):e00136. doi:10.1002/adbi.202500136

