## Supplementary file for "Computational Discovery and Evaluation of Natural Compounds Targeting Collagen-Modifying Enzymes: A Novel Therapeutic Strategy to Combat Non-Small Cell Lung Cancer"

**Table S1:** Grid box dimensions for all the proteins used for molecular docking in the current study.

| Biosynthetic Enzymes | Grid Center | | | Box Dimension | | | Binding site residues | Active site residue |
|---|---|---|---|---|---|---|---|---|
| | X | Y | Z | X | Y | Z | | |
| PLOD 2 | -8.11 | -20.945 | -45.9 | 40 | 56 | 52 | H666, D668, H718- $Fe^{2+}$ | R728 |
| P4HA 1 | 3.83 | -20.61 | -6.38 | 66 | 58 | 60 | H412, D414, H483 – $Fe^{2+}$ | R493 |

**Table S2:** Predicted binding affinity and estimated inhibition constant of Apigenin complexes

| | **AutoDock (kcal/mol)** | **MolModa (kcal/mol)** |
|---|---|---|
| PLOD2 +APIGENIN | -4.53 | -7.255 |
| P4HA1 + APIGENIN | -5.17 | -8.296 |
| PLOD2 +COSTUNOLIDE | -6.48 | -6.771 |
| P4HA1 + COSTUNOLIDE | -6.3 | -7.315 |

**Table S3: Structural information of the binding site residues of PLOD2 and P4HA1**

| **Protein** | **Residues** | **IC Value** | **Energy (kcal/mol)** |
|---|---|---|---|
| PLOD2 | H666 | 4.32 | -103.73 |
| | D668 | 4.32 | -121.03 |
| | H718 | 4.32 | -149.9 |
| | R728 | 4.32 | -108.11 |
| P4HA1 | H412 | 2.66 | -55.43 |
| | D414 | 1.3 | -49.64 |
| | H483 | 3.13 | -79.22 |
| | R493 | 1.82 | -67.08 |

**Table S4:** RMSF values of key active site residues upon binding of apigenin for PLOD2 and P4AH1, respectively

| **System** | **H666** | **D668** | **H718** | **R728** |
|---|---|---|---|---|

| | | | | |
|---|---|---|---|---|
| PLOD | 0.1857 | 0.1763 | 0.1973 | 0.1648 |
| PLOD Apigenin | 0.3352 | 0.3247 | 0.1619 | 0.1002 |
| | **H412** | **D414** | **H483** | **R493** |
| P4HA1 | 0.2336 | 0.2332 | 0.1433 | 0.3029 |
| P4HA1+Apigenin | 0.2262 | 0.2083 | 0.1616 | 0.2783 |

**Table S5:** Hydrogen bond analysis with Apigenin for PLOD2 and P4HA1, representing the mean, maximum and minimum H-bonds formed during simulation.

| Protein–Ligand Complex | Mean ± SD H-bonds | Minimum | Maximum |
|---|---|---|---|
| PLOD2–Apigenin | 0.47 ± 0.72 | 0 | 4 |
| P4HA1–Apigenin | 0.83 ± 0.70 | 0 | 4 |

**Table S6:** Binding free energy components calculated for the complexes of PLOD2 and P4H1 with Apigenin; all units are in kJ/mol.

| | **VDWAALS** | **EEL** | **GSOLV** | **TOTAL** |
|---|---|---|---|---|
| **PLOD + Apigenin** | -2615.2178 | -22787.7072 | -5805.22 | -6219.39 |
| **P4HA1 + Apigenin** | -1788.9695 | -16886.7246 | -3962.33 | -4952.13 |

**Table S7:** Computed Solvent Accessible Surface Area of PLOD2 and P4HA1 Complex with Apigenin and Costunolide

| **APOPROTEIN & LIGAND** | **SASA AVERAGE ($nm^2$)** |
|---|---|
| PLOD + APIGENIN | 403.73 |
| PLOD2 + COSTUNOLIDE | 409.901 |
| ONLY PLOD2 | 362.93 |
| P4HA1 + APIGENIN | 327.37 |
| P4HA1 + COSTUNOLIDE | 417.76 |
| ONLY P4HA1 | 338.62 |
